# Silica bead drying as a suitable preservation method for animal microbiome- and diet metabarcoding

**DOI:** 10.64898/2026.12.01.770295

**Authors:** Charlotte Enkvist, Elin Videvall

**Affiliations:** Department of Ecology and Genetics, Uppsala University, Uppsala, Sweden; Science for Life Laboratory (SciLifeLab), Uppsala University, Uppsala, Sweden

## Abstract

Long-term sample preservation, short-term field storage and sample transportation are some of the major challenges to wildlife genetic research, particularly as generating sequencing data has become increasingly accessible. Despite being the current gold-standard for sample preservation, freezer storage can be difficult to access in remote areas and expensive to maintain over time. Therefore, evaluating novel, cheap and accessible preservation and storage methods could lead to more opportunities for wildlife research. Here, we evaluate silica desiccation of fecal samples as such a method, that allows for simple, equipment-free, room-temperature storage. We extracted and sequenced both microbial (n = 16) and dietary profiles (n = 8) from paired replicates from captive wolverine (*Gulo gulo*) fecal samples using two different marker genes. We found no significant differences between frozen and silica-dried replicates in either microbial or dietary composition or diversity, indicating that silica desiccation may be a cost-effective and unbiased storage method for animal fecal samples.

## Introduction

Rapid advances in next-generation sequencing technology have facilitated research into host-associated microbiota evolution and diversity in wild populations. Despite lowered sequencing costs, microbiota research experiences many logistical challenges for wild sample collection, in particular for host species located in remote or difficult-to-access locations (Combrink et al., 2023). Non-invasive sampling, such as collecting feces, has been shown to be an effective approach for wildlife population genetic monitoring (Carroll et al., 2018). Host genetic analyses and microbiome studies may have different sample preservation requirements, thus, determining if samples originally collected for host genetic monitoring are suitable for additional molecular analyses may expand opportunities for wildlife research.

Microbiome research traditionally relies on rapid sample freezing in -20 to -80°C to ensure proper preservation, which can be both difficult to access during field sampling and costly to maintain long-term. Effective sample preservation for microbiome research must prevent post-collection microbial growth, shifts in community composition or richness, and DNA degradation, which all might introduce bias to down-stream analysis (Fountain-Jones et al., 2024; Weinroth et al., 2022). Preservation can be achieved through several mechanisms. RNAlater, which is commonly used, works by preventing degradation by RNases (Vandeputte et al., 2017). High-percent ethanol (95-99%) dehydrates the sample inhibiting degrading enzymes, and stabilizes cell membranes (Vandeputte et al., 2017). RNAlater and 95-99% ethanol are both commonly used for host-genomic sequences and have also been shown as an adequate preserver of microbial communities (Song et al. 2016). RNAlater can be very useful for specific applications requiring RNA molecules, e.g. transcriptomics, but is significantly more expensive than ethanol and can only provide short-term room-temperature storage which limits its usage (Vandeputte et al., 2017). Ethanol is inexpensive and readily available, but can be difficult to safely transport and store due to its fire-hazard and can inhibit downstream steps through e.g. PCR inhibition (Vandeputte et al., 2017).

To mitigate the downsides of ethanol preservation, some studies have tried combining high-proof ethanol preservation in combination with desiccation with silica beads (Nsubuga et al., 2004; Vandeputte et al., 2017; Michel et al., 2023). Sample desiccation works by removing water content in the sample, both inhibiting enzyme activity and microbial growth. Few studies have however systematically tested the use of only desiccation as a preservation method. Freeze and heat-assisted drying of samples has been shown to be potentially effective solutions (Shen et al., 2021; Bensch et al., 2022), but both require specialized equipment. Silica beads are cost-effective, readily available, easy to transport and store, and have been successfully used for host genomic analysis (Murphy et al., 2002, Soto-Calderón et al., 2009). Sample desiccation using silica has been shown to be useful for soil microbiomes (Smenderovac et al., 2024), although only sparsely tested for wildlife microbiomes (Vargas-Pellicer et al. 2019).

In this study, we tested the suitability of silica desiccation for fecal samples as a potential preservation method for wildlife microbiota and diet metabarcoding studies, by specifically targeting the bacterial 16S rRNA and vertebrate mitochondrial 12S genes. We used paired technical replicates comparing silica drying to freezer storage. The protocol was originally developed for genetic monitoring of large wild carnivores in Sweden and Norway. Fecal samples are collected from the wild directly into silica-filled tubes and transported and stored dry in room temperature before being used for host-genetic analysis (Naturvårdsverket, 2014). Here, we replicate the protocol to expand the potential usages for fecal samples as a cheap and effective sample storage method for wildlife microbiome and diet analysis.

## Methods

### Sample collection

For this study we used freshly collected fecal samples from six captive wolverines (*Gulo gulo*), located in four zoos in Sweden and Finland (Kolmården Zoo (KO), Skansen (SK), Vildriket prev. Järvzoo (VI) and Korkesaari/Helsinki Zoo (HE)) collected between 2023-2024 (Table S1). The samples were opportunistically collected from the animal enclosures by the zookeepers in sterile fecal collection tubes or plastic bags and transported frozen either by car or by over-night shipping and stored in -20°C at Uppsala University until the onset of the experiment.

### Experimental setup

To replicate the silica drying protocol established for the wild wolverine population survey, we followed the standardized protocols for non-invasive genetic monitoring of large carnivores in Scandinavia (Naturvårdsverket, 2014). Twenty samples were divided into two replicate batches; one batch was dried with silica beads (n = 20) and the others that we designated as control samples were kept in -20°C until extraction (n = 20). The samples undergoing silica preservation had about 1 cm^2^ of fecal material added to 35-40 mL 1-3 mm silica granules with indicator orange (CAS No. 10138-04-02) in 50 mL Falcon tubes (Corning Life Sciences, Durham, NC, USA), briefly frozen in -80°C for 72 hours, and then the silica dried samples were stored in room temperature in a dark cupboard for approximately two weeks. The brief low temperature freeze treatment (-80°C) was conducted as part of the standard biosafety procedure to kill potential eggs of the fox tapeworm parasite (*Echinococcus multilocularis*) in wild carnivore feces (Veit et al., 1995). All samples were extracted for bacterial DNA (n_silica_ = 20, n_control_ = 20) using the QIamp Powerfecal pro DNA kit (Qiagen, Hilden, Germany), following the manufacturer’s instructions.

### 16S rRNA amplification

Sample concentrations were quantified using Quant-iT PicoGreen dsDNA Assay Kit (Thermo Fisher Scientific, Waltham, MA, USA) and a TECAN infinite 200 PRO spectrophotometer (Tecan Instruments, Switzerland), then normalized to 0.25 ng/µL. For characterizing the microbial community, an aliquot of the extracted DNA was sent for amplification and library preparation at SciLifeLab in Stockholm, Sweden (Bonath, 2021; SciLifeLab, 2026). In short, samples were amplified in a 2-step PCR for the bacterial V3-V4 region using a phased primer pair, 341F (5’CCTACGGGNGGCWGCAG’3) and 805R (5’GACTACHVGGGTATCTAATCC’3) (Hugerth et al., 2014) with Illumina overhang sequences attached to the 5’ end. PCR was performed in 20 µL reactions and included 1X final concentration of Kapa HiFi HotStart 2X Master Mix (Roche, Switzerland), BSA (10 µg/µL) and a primer mix containing 7.5 µM of each primer. Cycling conditions were set to initial denaturing at 98°C for 2 min, 30 cycles of denaturing at 98°C for 20 sec, annealing at 54°C for 20 sec, elongation at 72°C for 15 sec, and a final elongation at 72°C for 2 min.

### 12S mt amplification

The same extracted material (n_silica_ = 20, n_control_ = 20) was used to amplify the 12S-V5 region of the vertebrate mitochondrial sequence with primers 12S-V5F (5’TAGAACAGGCTCCTCTAG’3) and 12S-V5R (5’TTAGATACCCCACTATGC’3) (Riaz et al., 2011). To reduce the amplification of carnivore host DNA (Shehzad et al., 2012; Hacker et al., 2022; McLennan et al., 2022; Yuan et al., 2024), the PCRs were run with the addition of a wolverine blocking oligo ‘*GuB’* (5’CTATGCCCAGCCCTAAACACAAACAATTTACTCAACAAAAT-C3-’3) designed in this study. The blocking oligo was designed to be long enough to overlap with both the primers and the host-specific sequence. The oligo also includes a C’3 terminal, meaning it preferentially binds to the host-template sequence and then prevents the polymerase from elongation during amplification (Vestheim and Jarman, 2008; Vestheim, Deagle and Jarman, 2011). In an initial trial, we tested different primer-blocking oligo ratios, both to verify that the primers successfully amplify diet and that the blocking-oligo reduces host-DNA; these amplicons were sent for test-sequencing using Sanger-sequencing at Macrogen, Netherlands (data not shown). Based on this trial, we decided to use a 5:1 blocker to primer ratio.

The DNA-extracts were amplified using the Kapa HiFi HotStart 2X Master Mix (Roche, Basel, Switzerland), in duplicate reactions of 35 µL including 1X concentration of the KAPA 2X kit, 0.1 µM of each 12S V5 primer, 0.5 µM GuB and 3 µL template DNA. Cycling conditions were set to initial denaturing at 95°C for 3 min, 40 total cycles of denaturing at 95°C for 30 sec, annealing at 64°C for 30 sec, elongation at 72°C for 15 sec, and a final elongation at 72°C for 2 min. The amplicons were verified on a 2% agarose gel and quantified using the Quant-iT PicoGreen dsDNA Assay Kit (Thermo Fisher Scientific, Waltham, MA, USA) and a TECAN infinite 200 PRO spectrophotometer (Tecan Instruments, Switzerland). After normalization, the amplicons were sent for library preparation and sequencing at SciLifeLab in Solna, Sweden.

### Library preparation and sequencing

Both 16S (microbiome) and 12S (diet) amplicons were amplified for a second time to anneal Illumina adapter and dual index sequences to the target amplicon. The second PCR step was performed in a 20µL reaction volume and included 1X Kapa HiFi HotStart 2X Master Mix (Roche, Basel, Switzerland), 7.5 µM each of i5 and i7 Illumina indexing primers. Cycling conditions were set to initial denaturing at 98°C for 2 min, 8 cycles of denaturing at 98°C for 20 sec, annealing at 55°C for 20 sec, elongation at 72°C for 15 sec, and a final elongation at 72°C for 2 min (Bonath, 2021; SciLifeLab, 2026). Finally, 16S libraries were sequenced on an Illumina NextSeq 2000 P1 for 300x2 cycles, and the 12S libraries were sequenced on a NextSeq 2000 P1 for 150x2 cycles in separate sequencing runs at SciLifeLab in Stockholm, Sweden.

### Sequencing data pre-processing

#### 16S rRNA amplicon data

We performed an initial quality assessment using FastQC v0.12.1 (Andrews, 2010) and MultiQC v1.33 (Ewels et al., 2016) and trimmed adapter and primer sequences using Cutadapt v. 5.22 (Martin, 2011), discarding reads less than 10bp long and those not containing primer sequences. We then loaded the raw data files into RStudio (Posit team, 2024) using R v.4.4.1 (R Core Team, 2024). To assess the quality of trimmed reads we used DADA2 v. 1.32.0 (Callahan, B. J. et al., 2016) (‘*filterAndTrim*’) with truncLen = (270,250); maxEE = (2,2); and trimLeft = (10,10). We used adapted non-default error-rate estimations for binned quality scores developed for the new Illumina sequencing platforms (Price, 2021). Samples were filtered for chimeras and assigned taxonomic labels using a classifier curated from the SILVA 16S database v. 183.2 (Quast et al., 2013; Glöckner et al., 2017; Callahan, 2024). Metadata, the ASV table and taxonomic labels were merged into one PhyloSeq object (McMurdie and Holmes, 2013). A phylogenetic tree was generated by extracting the ASV sequences, importing them into QIIME2 v. 2026.4 (Bolyen et al., 2019) and then running the ‘*align-to-tree-mafft-fasttree’* function. The tree was then imported back into R using the package Ape v. 5.8.1 (Paradis and Schliep, 2019) and merged with the PhyloSeq object (McMurdie and Holmes, 2013). Only samples which had both a control and silica dried replicate successfully sequenced were retained in the data set.

#### 12S mt amplicon data

We first assessed the quality of the reads with FastQC v0.12.1 (Andrews, 2010) and MultiQC v1.33 (Ewels et al., 2016), and then removed primer and adapter sequences using Cutadapt v. 5.22 (Martin, 2011), filtering the sequences with minimum length 10bp and those not containing primer sequences. The reads were then processed using the program Obitools4 (Boyer et al., 2016) by first pairing paired reads (‘*obipairing*’) and removing those failing to merge correctly (‘*obigrep*’). We then dereplicated the reads by merging sequences with 100% identity (‘*obiuniq’)* and removed reads with ambiguous bases (‘*obigrep*’). We also removed very rare variants with less than 10 global reads (‘*obigrep*’). We curated a reference database by downloading full-length 12S sequences from the MIDORI2 sequence database (Leray, Knowlton and Machida, 2022) and using crabs v. v1.14.0 (Jeunen et al., 2023) to perform in-silica PCR with the target-specific primer sequences (‘*in-silica-pcr*’). The reference sequences were filtered to only contain taxa within class *Chordata*. The remaining NCBI accession numbers were downloaded using ‘*obitaxonomy*’ and appended to the MIDORI2 reference sequences. Variants were also filtered for suspected chimeras with ‘*obiclean*’ (suspected variants with less than 5% abundance of the parental sequences were removed). The reads were then aligned to reference sequences using ‘*obiannotate*’ with Obitools4, and the subsequent .csv output (Table S2) was loaded into R (R Core Team, 2024). Sequences with less than 95% identity match to the database were manually verified to being of poor quality through an individual BLAST search (Altschul et al., 1990) and subsequently removed. One variant was however identified as *Gallus gallus* with 100% sequence identity match and manually assigned to this taxon. Finally, singleton sequence variants were removed. Only samples which had both a control and silica dried replicate were retained in the data set.

#### Statistics

To compare differences in alpha diversity between silica dried and control samples, we normalized for read-depth by rarefying to the per-sample minimum depth of 15713 reads for the 16S microbiota data. The 12S mt diet data was initially analyzed using both rarefied and un-rarefied data, but as the statistical test results were identical, the unrarefied data was used to maximize data-retention. Differences in alpha diversity for either microbiota or diet diversity between silica-dried and control samples were tested for both Observed richness and Pielou’s Evenness using paired Wilcoxon signed-rank tests, with replicates paired by sample ID.

We visually inspected the compositional differences of control and silica samples between either microbiota or diet using a PCA based on Aitchinson’s distance metric. We also evaluated the composition using Bray-Curtis and unweighted Uni-Frac distances (see Supporting Information 1). Differences in microbial composition were tested using paired PERMANOVA on Aitchinson’s, Bray-Curtis and unweighted Uni-frac distances, implemented with the ‘*pairwise*.*adonis2’* function in the R package *pairwiseAdonis* v. 0.4.1 (Martinez Arbizu, 2020; Oksanen et al., 2022). Permutations were restricted within sample pairs using ‘*strata*’. Difference in diet composition were tested on Aitchinson’s and Bray-Curtis distances, again using the paired PERMANOVA with the ‘*pairwise*.*adonis2’* function and restricted permutations to replicates (Martinez Arbizu, 2020; Oksanen et al., 2022).

## Results

In total, 16 paired samples were retained after sequencing and filtering for 16S microbiota dataset, whilst only eight paired samples were retained for the 12S mt diet dataset. Despite the poorer overall sample retention rate within the diet dataset, the control and silica dried samples did equally well through sequencing, indicating no systematic bias. After filtering, the 16S dataset retained 38k ASVs and an average read count of 290k per sample. The 12S sequences retained fewer reads, with a mean per-sample coverage of 3739 reads and 14 identified taxa.

### 16S microbiome diversity

We found no significant differences of the alpha diversity in the microbiota between silica and control samples, for both richness (Wilcoxon test, V = 67, p-value = 0.712) and evenness (Wilcoxon test, V = 40, p = 0.115). Although there was some variability in diversity between samples (fig. 2), there was no distinct directionality between control and silica samples.

**Fig 1.**
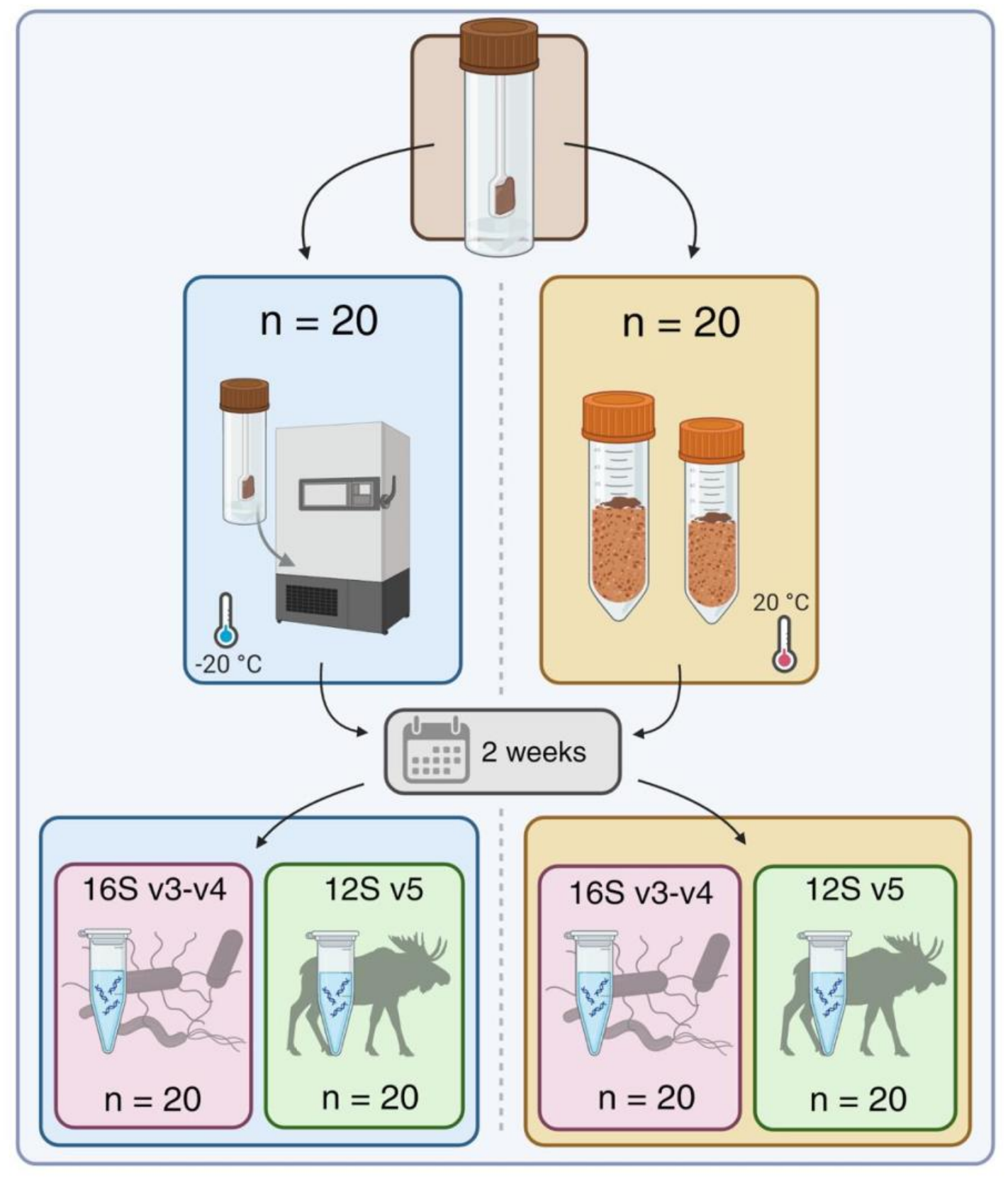
Experiment schematic. All replicates originated from n = 20 wolverine fecal samples, that were split into control (left) and silica-dried (right) samples. These were then stored at - 20°C (control) or room temperature (silica) for two weeks. Samples were subsequently extracted for DNA, amplified and sequenced to target a microbiome marker (16S) and vertebrate diet marker (12S). Figure was created in BioRender. Videvall, E. (2026) https://BioRender.com/3qb9ngq.

**Fig 2.**
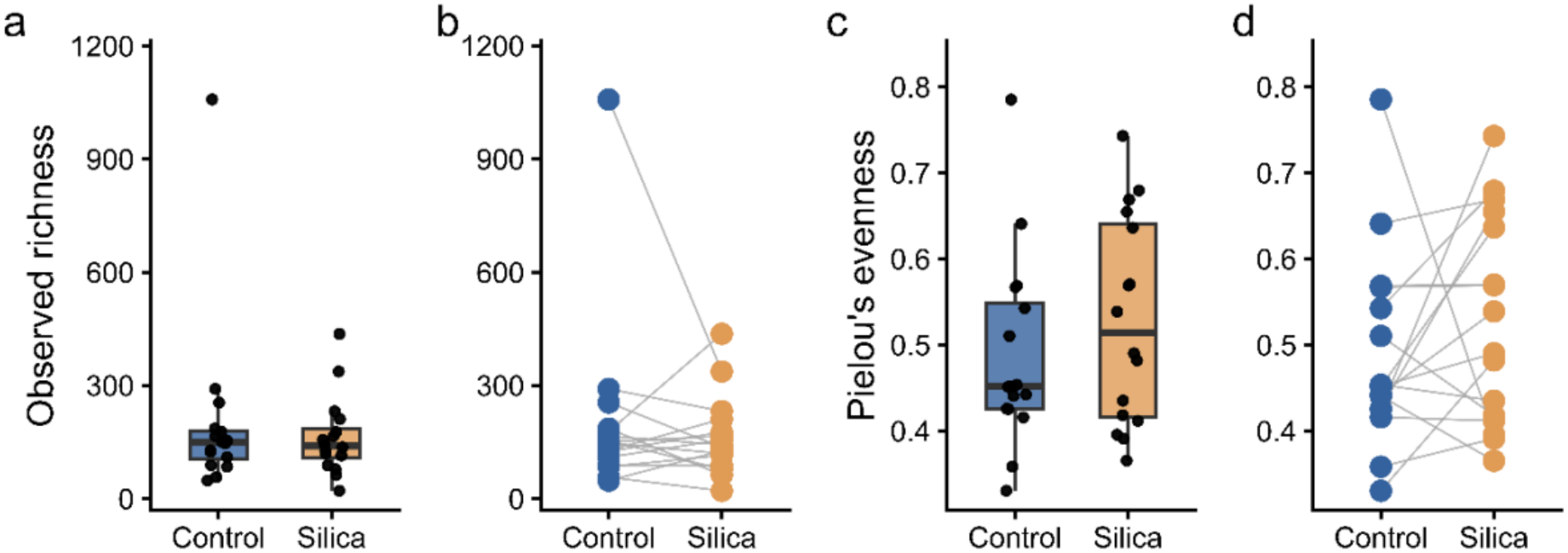
Alpha diversity comparison of microbiota between control and silica samples for a-b) observed richness and c-d) Pielou Evenness. Lines indicate paired replicates, n = 16.

### 16S microbiome composition

There were high overall levels of between-sample variation in microbiota composition (fig. 3a). There were, however, no obvious directionality or pattern in compositional change (fig. 3b) nor any statistically significant differences between treatments: the paired Adonis test was non-significant for Aitchinson (R^2^ = 0.02, p = 0.20), Bray-Curtis (R^2^ = 0.01, p = 0.44) (fig. S1) and Unweighted Unifrac (R^2^ = 0.025, p = 0.55) (fig. S2).

**Fig 3.**
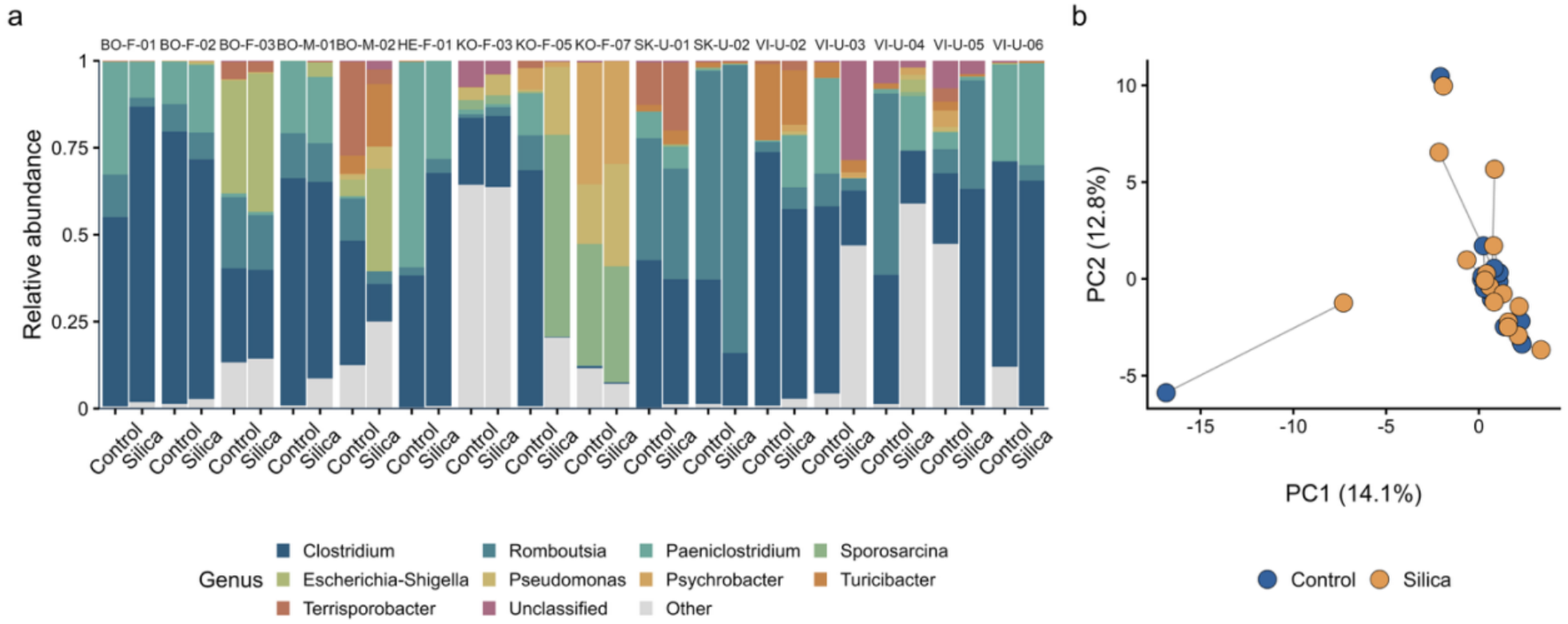
a) Barplot of the relative abundance of microbial genera across paired control and silica dried samples, b) PCA of microbiome Aitchinson’s distance between silica and control replicates. Lines indicate paired replicates.

**Fig 4.**
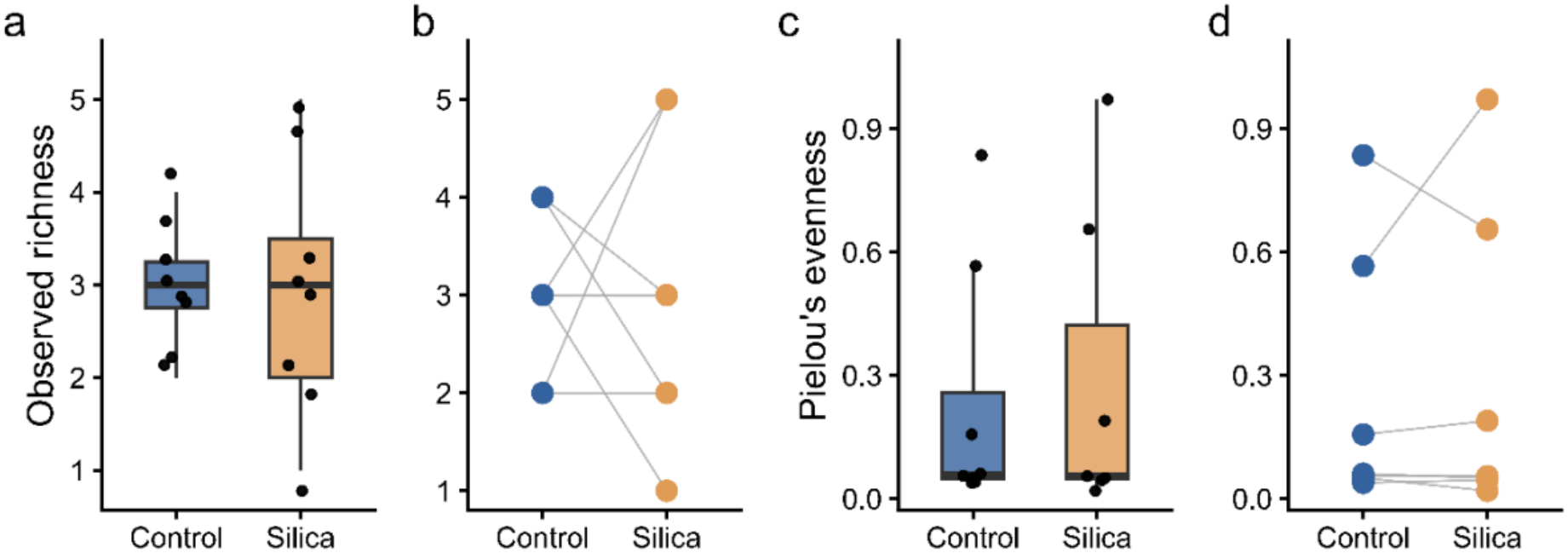
Alpha diversity comparison of diet between control and silica samples for a-b) observed richness (n = 8) and c-d) Pielou Evenness (n = 7). Lines indicate paired replicates.

### 12S diet diversity

We found no significant differences in the alpha diversity of diet between silica and control samples, for both richness (Wilcoxon test, V = 7, p = 1) and evenness (V = 14, p = 1).

### 12S diet composition

We recovered over-all quite consistent dietary profiles between silica and control samples (fig. 5a) with no obvious groupings (fig. 5b). The paired Adonis test was non-significant for both Aitchinson’s distance (R^2^ = 0.02, p = 0.2) (fig. 5b) and Bray-Curtis (R^2^ = 0.01, p = 0.75) (fig S3).

**Fig 5.**
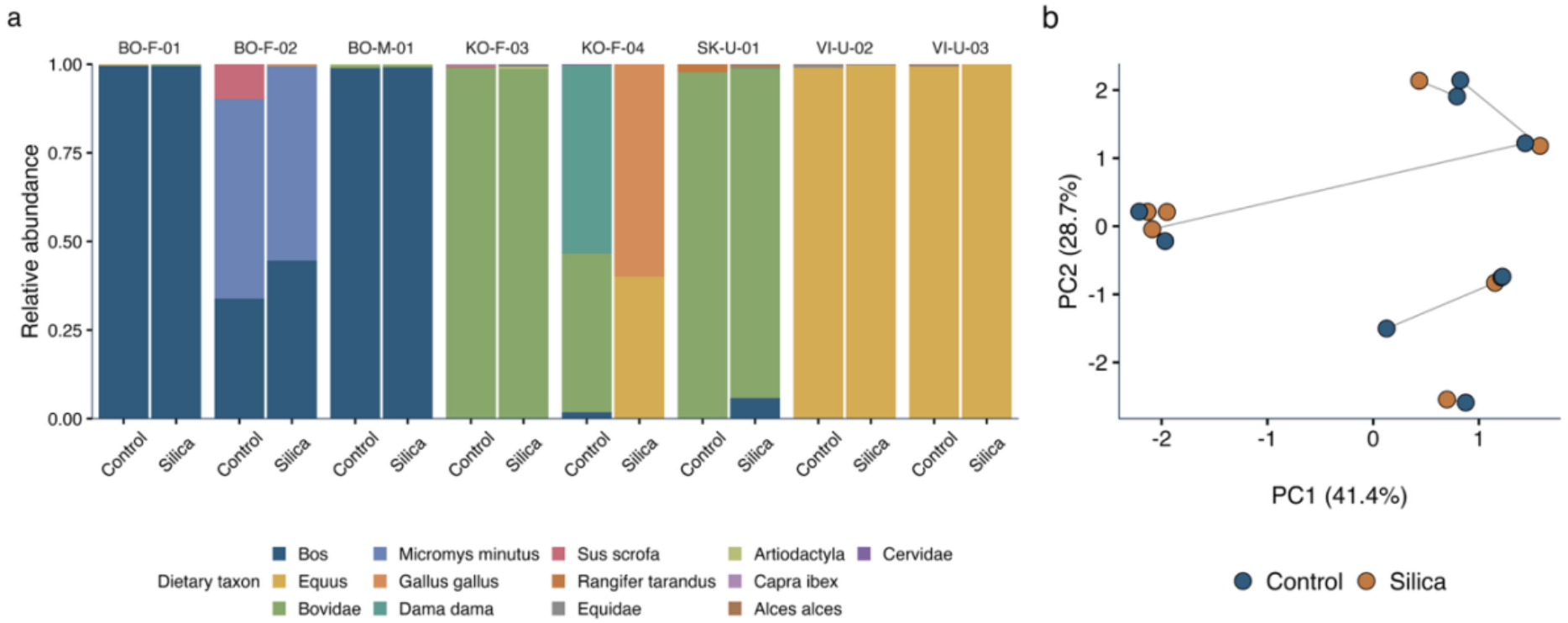
a) Barplot of relative abundances of assigned dietary taxa by paired samples, b) PCA of diet Aitchinson’s distance between silica and control replicates. Lines indicate paired replicates.

## Discussion

Over-all, the silica-drying method of fecal samples worked as well as the control (freezer-stored) method. We found no systematic biases or differences in paired replicates between silica and control samples in either microbiome or diet composition or diversity. The variance between samples was quite high, which is normal and expected for carnivore fecal samples (Zoelzer, Burger and Dierkes, 2021) compared to e.g. herbivorous mammals. Despite this variation, the composition between sample replicates was not statistically different, indicating that we captured most of the taxonomic diversity between both silica and control samples. There was also no distinguishable directionality of one of the methods, e.g. higher taxonomic richness in control samples, indicating any systematic bias.

The sequencing of the dietary marker did not succeed as well as anticipated (8 of 20 pairs passed all quality thresholds in the end), but this low success rate did not affect the results of this experiment as all samples, regardless of storage method, had similar sample retention rate and sequence depth. The diet obtained via sequencing corresponded largely with the dietary information we received from the zoos; however, this information was sparse and we are therefore unable to verify potential missing taxa from their diet. One source of bias that is likely to explain a large part of the variation between replicates, is that we did not homogenize the samples before DNA extractions, which would have reduced variation simply from sampling slightly different parts of the feces. Despite this sampling bias, only KO-F-04 and KO-F-05 seemed to largely differ in terms of taxa captured for diet and microbiome respectively, whereas the other sample replicates remain quite consistent.

A similar study in house sparrows (*Passer domesticus)* found some shifts in proportions of bacterial phyla from silica drying of feces compared to storage in ethanol or RNAlater (Vargas-Pellicer et al., 2019). This result could be due to host-specific differences in the samples or bacterial community, or to their larger sample size, potentially capturing finer-scale differences. Another possible reason is differences in preservation methods. For example, Vargas-Pellicer et al. (2019) used an open cryovial inside a container with silica as opposed to direct contact with the silica. Additionally, sample characteristics such as initial moisture content may vary considerably between species (Turner, Cizauskas and Getz, 2010; Frank et al., 2017). Due to this variation, we expect the proportion of silica bead to sample ratio may need to be adjusted for new host species to account for their specific moisture content.

In conclusion, we found silica desiccation as a sample preservation method for wolverine feces to be a cheap, efficient and reliable method that did not introduce bias to amplicon sequencing. Our results suggest that silica desiccation could be useful for research into wildlife diet or microbiome and more broadly applicable to other species.

## Acknowledgments

This study was supported by the Swedish Research Council (2023-05026) and the Birgitta Sintring Foundation (S2023-0027) to E.V., and by the Foundation for Zoological Research to C.E. The authors wish to thank the staff at Kolmården zoo, Skansen, Borås Zoo, Helsinki Zoo/Korkesaari Zoo) and Vildriket (formerly Järvzoo) for collecting and providing samples for this study. The authors acknowledge support from the National Genomics Infrastructure (NGI) in Stockholm for library preparations and sequencing and SNIC/Uppsala Multidisciplinary Center for Advanced Computational Science for assistance with sequencing.

## Author Contributions

E.V. and C.E. conceived and designed the study. C.E. performed lab work and data analysis and visualization. C.E. and E.V. interpreted the data. C.E. wrote the manuscript first draft. C.E. and E.V. reviewed and edited the manuscript. E.V. provided and C.E. assisted with project funding acquisition. All authors approved the final manuscript.

## Data availability

Supporting information has been made available online. Sequences will be uploaded to the European Nucleotide Archive (ENA) under accession number (PRJEB130754).

## References

Altschul, Stephen F., Gish, Warren, Miller, Webb, Myers, Eugene W. and Lipman, David J. (1990). Basic local alignment search tool. Journal of Molecular Biology, 215(3), p. 403–410, doi:10.1016/S0022-2836(05)80360-2.

Andrews, Simon (2010). FastQC: A Quality Control Tool for High Throughput Sequence Data. https://www.bioinformatics.babraham.ac.uk/projects/fastqc/.

NGI Sweden » Illumina 16S (V3/V4) library preparation. https://ngisweden.scilifelab.se/methods/illumina-16s-sequencing-2/ Accessed: 2026-11-23.

Bensch, Hanna M., Tolf, Conny, Waldenström, Jonas, Lundin, Daniel and Zöttl, Markus (2022). Freeze-drying can replace cold-chains for transport and storage of fecal microbiome samples. PeerJ, 10, p. e13095, doi:10.7717/peerj.13095.

Bolyen, Evan, Rideout, Jai Ram, Dillon, Matthew R., Bokulich, Nicholas A., Abnet, Christian C., Al-Ghalith, Gabriel A., Alexander, Harriet, Alm, Eric J., Arumugam, Manimozhiyan, Asnicar, Francesco, Bai, Yang, Bisanz, Jordan E., Bittinger, Kyle, Brejnrod, Asker, Brislawn, Colin J., Brown, C. Titus, Callahan, Benjamin J., Caraballo-Rodríguez, Andrés Mauricio, Chase, John, Cope, Emily K., Da Silva, Ricardo, Diener, Christian, Dorrestein, Pieter C., Douglas, Gavin M., Durall, Daniel M., Duvallet, Claire, Edwardson, Christian F., Ernst, Madeleine, Estaki, Mehrbod, Fouquier, Jennifer, Gauglitz, Julia M., Gibbons, Sean M., Gibson, Deanna L., Gonzalez, Antonio, Gorlick, Kestrel, Guo, Jiarong, Hillmann, Benjamin, Holmes, Susan, Holste, Hannes, Huttenhower, Curtis, Huttley, Gavin A., Janssen, Stefan, Jarmusch, Alan K., Jiang, Lingjing, Kaehler, Benjamin D., Kang, Kyo Bin, Keefe, Christopher R., Keim, Paul, Kelley, Scott T., Knights, Dan, Koester, Irina, Kosciolek, Tomasz, Kreps, Jorden, Langille, Morgan G. I., Lee, Joslynn, Ley, Ruth, Liu, Yong-Xin, Loftfield, Erikka, Lozupone, Catherine, Maher, Massoud, Marotz, Clarisse, Martin, Bryan D., McDonald, Daniel, McIver, Lauren J., Melnik, Alexey V., Metcalf, Jessica L., Morgan, Sydney C., Morton, Jamie T., Naimey, Ahmad Turan, Navas-Molina, Jose A., Nothias, Louis Felix, Orchanian, Stephanie B., Pearson, Talima, Peoples, Samuel L., Petras, Daniel, Preuss, Mary Lai, Pruesse, Elmar, Rasmussen, Lasse Buur, Rivers, Adam, Robeson, Michael S., Rosenthal, Patrick, Segata, Nicola, Shaffer, Michael, Shiffer, Arron, Sinha, Rashmi, Song, Se Jin, Spear, John R., Swafford, Austin D., Thompson, Luke R., Torres, Pedro J., Trinh, Pauline, Tripathi, Anupriya, Turnbaugh, Peter J., Ul-Hasan, Sabah, van der Hooft, Justin J. J., Vargas, Fernando, Vázquez-Baeza, Yoshiki, Vogtmann, Emily, von Hippel, Max, Walters, William, Wan, Yunhu, Wang, Mingxun, Warren, Jonathan, Weber, Kyle C., Williamson, Charles H. D., Willis, Amy D., Xu, Zhenjiang Zech, Zaneveld, Jesse R., Zhang, Yilong, Zhu, Qiyun, Knight, Rob and Caporaso, J. Gregory (2019). Reproducible, interactive, scalable and extensible microbiome data science using QIIME 2. Nature Biotechnology, 37(8), p. 852–857, doi:10.1038/s41587-019-0209-9.

Bonath (2021). Tech note: Increase complexity of amplicon libraries using phased primers. https://ngisweden.scilifelab.se/2021/01/tech-note-increase-complexity-of-amplicon-libraries-using-phased-primers/.

Boyer, Frédéric Mercier, Céline, Bonin, Aurélie, Le Bras, Yvan, Taberlet Pierre and Coissac, Eric (2016). obitools: a unix-inspired software package for DNA metabarcoding. Molecular Ecology Resources, 16(1), p. 176–182, doi:10.1111/1755-0998.12428.

Callahan, Benjamin (2024). Silva taxonomic training data formatted for DADA2 (Silva version 138.2), doi:10.5281/zenodo.14169026.

Callahan, Benjamin J., McMurdie, Paul J., Rosen, Michael J., Han, Andrew W., Johnson, Amy Jo A. and Holmes, Susan P. (2016). DADA2: High-resolution sample inference from Illumina amplicon data. Nature Methods, 13(7), p. 581–583, doi:10.1038/nmeth.3869.

Carroll, Emma L., Bruford, Mike W., DeWoody, J. Andrew, Leroy, Gregoire, Strand, Alan, Waits, Lisette and Wang, Jinliang (2018). Genetic and genomic monitoring with minimally invasive sampling methods. Evolutionary Applications, 11(7), p. 1094–1119, doi:10.1111/eva.12600.

Combrink, Leigh, Humphreys, Ian R., Washburn, Quinn, Arnold, Holly K., Stagaman, Keaton, Kasschau, Kristin D., Jolles, Anna E., Beechler, Brianna R. and Sharpton, Thomas J. (2023). Best practice for wildlife gut microbiome research: A comprehensive review of methodology for 16S rRNA gene investigations. Frontiers in Microbiology, 14.

Ewels, Philip, Magnusson, Måns, Lundin, Sverker and Käller, Max (2016). MultiQC: summarize analysis results for multiple tools and samples in a single report. Bioinformatics, 32(19), p. 3047–3048, doi:10.1093/bioinformatics/btw354.

Fountain-Jones, Nicholas M., Giraud, Tatiana, Zinger, Lucie, Bik, Holly, Creer, Simon and Videvall, Elin (2024). Molecular ecology of microbiomes in the wild: Common pitfalls, methodological advances and future directions. Molecular Ecology, 33(2), p. e17223, doi:10.1111/mec.17223.

Frank, Kevin, Brückner, Adrian, Hilpert, Andrea, Heethoff, Michael and Blüthgen, Nico (2017). Nutrient quality of vertebrate dung as a diet for dung beetles. Scientific Reports, 7(1), p. 12141, doi:10.1038/s41598-017-12265-y.

Glöckner, Frank Oliver, Yilmaz, Pelin, Quast, Christian, Gerken, Jan, Beccati, Alan, Ciuprina, Andreea, Bruns, Gerrit, Yarza, Pablo, Peplies, Jörg, Westram, Ralf and Ludwig, Wolfgang (2017). 25 years of serving the community with ribosomal RNA gene reference databases and tools. Journal of Biotechnology, 261, p. 169–176, doi:10.1016/j.jbiotec.2017.06.1198.

Hacker, Charlotte E., Cong, Wei, Xue, Yadong, Li, Jia, Zhang, Yu, Wu, Liji, Ji, Yunrui, Dai, Yunchuan, Li, Ye, Jin, Lixiao, Li, Diqiang, Zhang, Jingyu, Janecka, Jan E. and Zhang, Yuguang (2022). Dietary diversity and niche partitioning of carnivores across the Qinghai–Tibetan Plateau of China using DNA metabarcoding. Journal of Mammalogy, 103(5), p. 1005–1018, doi:10.1093/jmammal/gyac044.

Hugerth, Luisa W., Wefer, Hugo A., Lundin, Sverker, Jakobsson, Hedvig E., Lindberg, Mathilda, Rodin, Sandra, Engstrand, Lars and Andersson, Anders F. (2014). DegePrime, a Program for Degenerate Primer Design for Broad-Taxonomic-Range PCR in Microbial Ecology Studies. Applied and Environmental Microbiology, 80(16), p. 5116–5123, doi:10.1128/AEM.01403-14.

Jeunen, Gert-Jan, Dowle, Eddy, Edgecombe, Jonika, von Ammon, Ulla, Gemmell, Neil J. and Cross, Hugh (2023). crabs—A software program to generate curated reference databases for metabarcoding sequencing data. Molecular Ecology Resources, 23(3), p. 725–738, doi:10.1111/1755-0998.13741.

Leray, Matthieu, Knowlton, Nancy and Machida, Ryuji J. (2022). MIDORI2: A collection of quality controlled, preformatted, and regularly updated reference databases for taxonomic assignment of eukaryotic mitochondrial sequences. Environmental DNA, 4(4), p. 894–907, doi:10.1002/edn3.303.

Martin, Marcel (2011). Cutadapt removes adapter sequences from high-throughput sequencing reads. EMBnet.journal, 17(1), p. 10–12, doi:10.14806/ej.17.1.200.

Martinez Arbizu, Pedro (2020). pairwiseAdonis: Pairwise multilevel comparison using adonis, Version 0.4. https://github.com/pmartinezarbizu/pairwiseAdonis.

McLennan, Elspeth A., Wise, Phil, Lee, Andrew V., Grueber, Catherine E., Belov, Katherine and Hogg, Carolyn J. (2022). DNA metabarcoding reveals a broad dietary range for Tasmanian devils introduced to a naive ecosystem. Ecology and Evolution, 12(5), p. e8936, doi:10.1002/ece3.8936.

McMurdie, Paul J. and Holmes, Susan (2013). phyloseq: An R Package for Reproducible Interactive Analysis and Graphics of Microbiome Census Data. PLOS ONE, 8(4), p. e61217, doi:10.1371/journal.pone.0061217.

Michel, Alice, Minocher, Riana, Niehoff, Peter-Philip, Li, Yuhong, Nota, Kevin, Gadhvi, Maya A., Su, Jiancheng, Iyer, Neetha, Porter, Amy, Ngobobo-As-Ibungu, Urbain, Binyinyi, Escobar, Nishuli Pekeyake, Radar, Parducci, Laura, Caillaud Damien and Guschanski, Katerina (2023). Isolated Grauer’s gorilla populations differ in diet and gut microbiome. Molecular Ecology, 32(23), p. 6523–6542, doi:10.1111/mec.16663.

Murphy, Melanie A., Waits, Lisette P., Kendall, Katherine C., Wasser, Samuel K., Higbee, Jerry A. and Bogden, Robert (2002). An evaluation of long-term preservation methods for brown bear (Ursus arctos) faecal DNA samples. Conservation Genetics, 3(4), p. 435–440, doi:10.1023/A:1020503330767.

Nsubuga, A. M., Robbins, M. M., Roeder, A. D., Morin, P. A., Boesch, C. and Vigilant, L. (2004). Factors affecting the amount of genomic DNA extracted from ape faeces and the identification of an improved sample storage method. Molecular Ecology, 13(7), p. 2089–2094, doi:10.1111/j.1365-294X.2004.02207.x.

Oksanen, Jari, Simpson, Gavin, Blanchet, F. Guillaume, Kindt, Roeland, Legendre, Pierre, Minchin, Peter, hara, R., Solymos, Peter, Stevens, HENRY, Szöcs, Eduard, Wagner, Helene, Barbour, Matt, Bedward, Michael, Bolker, Ben, Borcard, Daniel, Carvalho, Gustavo, Chirico, Michael, De Cáceres, Miquel, Durand, Sesbastien and Weedon, James (2022). vegan community ecology package version 2.6-2 April 2022.

Paradis, Emmanuel and Schliep, Klaus (2019). ape 5.0: an environment for modern phylogenetics and evolutionary analyses in R. Bioinformatics, 35(3), p. 526–528, doi:10.1093/bioinformatics/bty633.

Posit team (2024). RStudio: Integrated Development Environment for R. Boston, MA: Posit Software, PBC. http://www.posit.co/.

Price (2021). DADA2 GitHub issue #1307: Error-rate estimation. https://github.com/benjjneb/dada2/issues/1307.

Quast, Christian, Pruesse, Elmar, Yilmaz, Pelin, Gerken, Jan, Schweer, Timmy, Yarza, Pablo, Peplies, Jörg and Glöckner, Frank Oliver (2013). The SILVA ribosomal RNA gene database project: improved data processing and web-based tools. Nucleic Acids Research, 41(D1), p. D590–D596, doi:10.1093/nar/gks1219.

R Core Team (2024). R: A Language and Environment for Statistical Computing. Vienna, Austria: R Foundation for Statistical Computing. https://www.R-project.org/.

Riaz, Tiayyba, Shehzad, Wasim, Viari, Alain, Pompanon, François, Taberlet, Pierre and Coissac, Eric (2011). ecoPrimers: inference of new DNA barcode markers from whole genome sequence analysis. Nucleic Acids Research, 39(21), p. e145, doi:10.1093/nar/gkr732.

Shehzad, Wasim, Riaz, Tiayyba, Nawaz, Muhammad A., Miquel, Christian, Poillot, Carole, Shah, Safdar A., Pompanon, François, Coissac, Eric and Taberlet, Pierre (2012). Carnivore diet analysis based on next-generation sequencing: application to the leopard cat (Prionailurus bengalensis) in Pakistan. Molecular Ecology, 21(8), p. 1951–1965, doi:10.1111/j.1365-294X.2011.05424.x.

Shen, Wei, Wu, Di, Qiu, Wen and Yi, Xinzhu (2021). Evaluation of freeze-drying for quantification of the microbiome and metabolome in neonatal faecal samples. Medicine in Microecology, 8, p. 100044, doi:10.1016/j.medmic.2021.100044.

Smenderovac, Emily, Emilson, Caroline, Rheault, Karelle, Brazeau, Élodie, Morency, Marie-Josée, Gagné, Patrick, Venier, Lisa and Martineau, Christine (2024). Drying as an effective method to store soil samples for DNA-based microbial community analyses: a comparative study. Scientific Reports, 14(1), p. 1725, doi:10.1038/s41598-023-50541-2.

Soto-Calderón, Iván D., Ntie, Stephan, Mickala, Patrick, Maisels, Fiona, Wickings, Elizabeth J. and Anthony, Nicola M. (2009). Effects of storage type and time on DNA amplification success in tropical ungulate faeces. Molecular Ecology Resources, 9(2), p. 471–479, doi:10.1111/j.1755-0998.2008.02462.x.

Turner, W. C., Cizauskas, C. A. and Getz, W. M. (2010). Variation in faecal water content may confound estimates of gastro-intestinal parasite intensity in wild African herbivores. Journal of helminthology, 84(1), p. 99–105, doi:10.1017/S0022149X09990320.

Vandeputte, Doris, Tito, Raul Y., Vanleeuwen, Rianne, Falony, Gwen and Raes, Jeroen (2017). Practical considerations for large-scale gut microbiome studies. FEMS Microbiology Reviews, 41(Supplement_1), p. S154–S167, doi:10.1093/femsre/fux027.

Vargas-Pellicer, Paula, Watrobska, Cecylia, Knowles, Sarah, Schroeder, Julia and Banks-Leite, Cristina (2019). How should we store avian faecal samples for microbiota analyses? Comparing efficacy and cost-effectiveness. Journal of Microbiological Methods, 165, p. 105689, doi:10.1016/j.mimet.2019.105689.

Veit, P., Bilger, B., Schad, V., Schäfer, J., Frank, W. and Lucius, R. (1995). Influence of environmental factors on the infectivity of Echinococcus multilocularis eggs. Parasitology, 110(1), p. 79–86, doi:10.1017/S0031182000081075.

Vestheim, Hege, Deagle, Bruce E. and Jarman, Simon N. (2011). Application of Blocking Oligonucleotides to Improve Signal-to-Noise Ratio in a PCR. In: Park, Daniel J. (ed.) PCR Protocols. Totowa, NJ: Humana Press, p. 265–274. 10.1007/978-1-60761-944-4_19.

Vestheim, Hege and Jarman, Simon N. (2008). Blocking primers to enhance PCR amplification of rare sequences in mixed samples – a case study on prey DNA in Antarctic krill stomachs. Frontiers in Zoology, 5(1), p. 12, doi:10.1186/1742-9994-5-12.

Weinroth, Margaret D., Belk, Aeriel D., Dean, Chris, Noyes, Noelle, Dittoe, Dana K., Rothrock, Michael J., Ricke, Steven C., Myer, Phillip R., Henniger, Madison T., Ramírez, Gustavo A., Oakley, Brian B., Summers, Katie Lynn, Miles, Asha M., Ault-Seay, Taylor B., Yu, Zhongtang, Metcalf, Jessica L. and Wells, James E. (2022). Considerations and best practices in animal science 16S ribosomal RNA gene sequencing microbiome studies. Journal of Animal Science, 100(2), p. skab346, doi:10.1093/jas/skab346.

Yuan, Jiatong, Deng, Yawen, Ge, Jianping, Wang, Hongfang, Guan, Yu and Bao, Lei (2024). Application of DNA metabarcoding in the dietary pattern of a nonbreeding white-tailed eagle population in Northeast Asia under supplementary feeding. Global Ecology and Conservation, 56, p. e03297, doi:10.1016/j.gecco.2024.e03297.

Zoelzer, Franziska, Burger, Anna Lena and Dierkes, Paul Wilhelm (2021). Unraveling differences in fecal microbiota stability in mammals: from high variable carnivores and consistently stable herbivores. Animal Microbiome, 3, p. 77, doi:10.1186/s42523-021-00141-0.

