## Supplementary Figures 1-3 for "Silica bead drying as a suitable preservation method for animal microbiome- and diet metabarcoding"

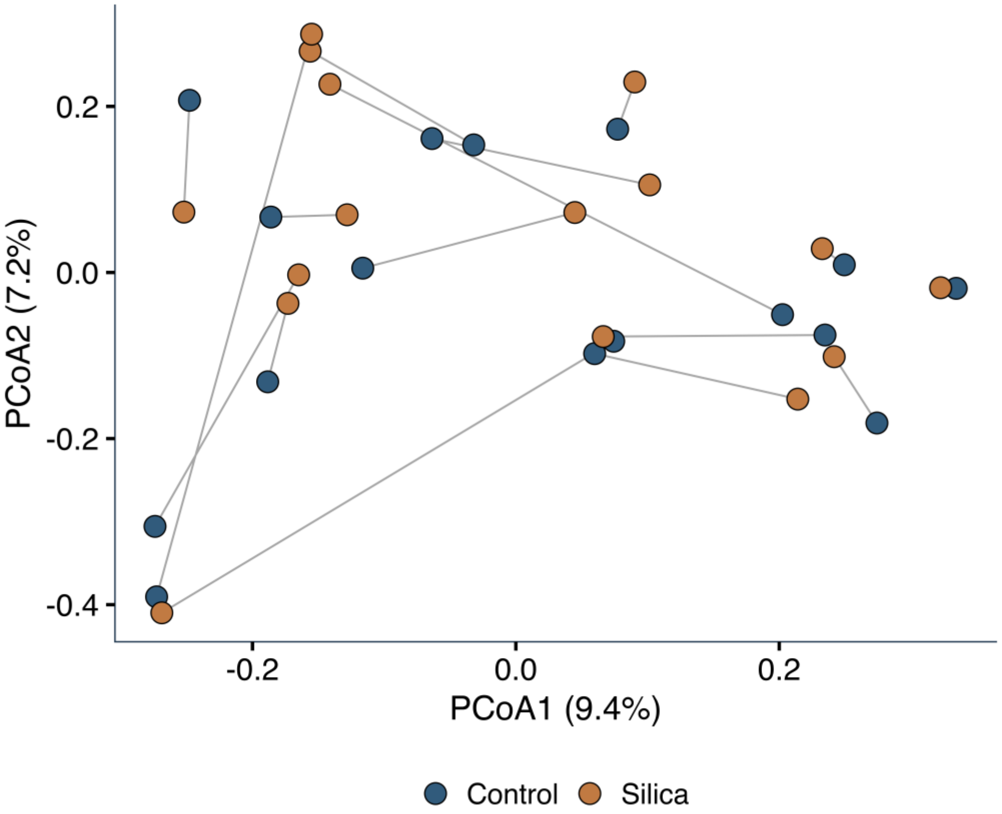


*Supplementary figure 1. PCoA of Unweighted Unifrac distances of microbiome, with control (blue) and silica (orange) samples. Lines indicate replicates.*

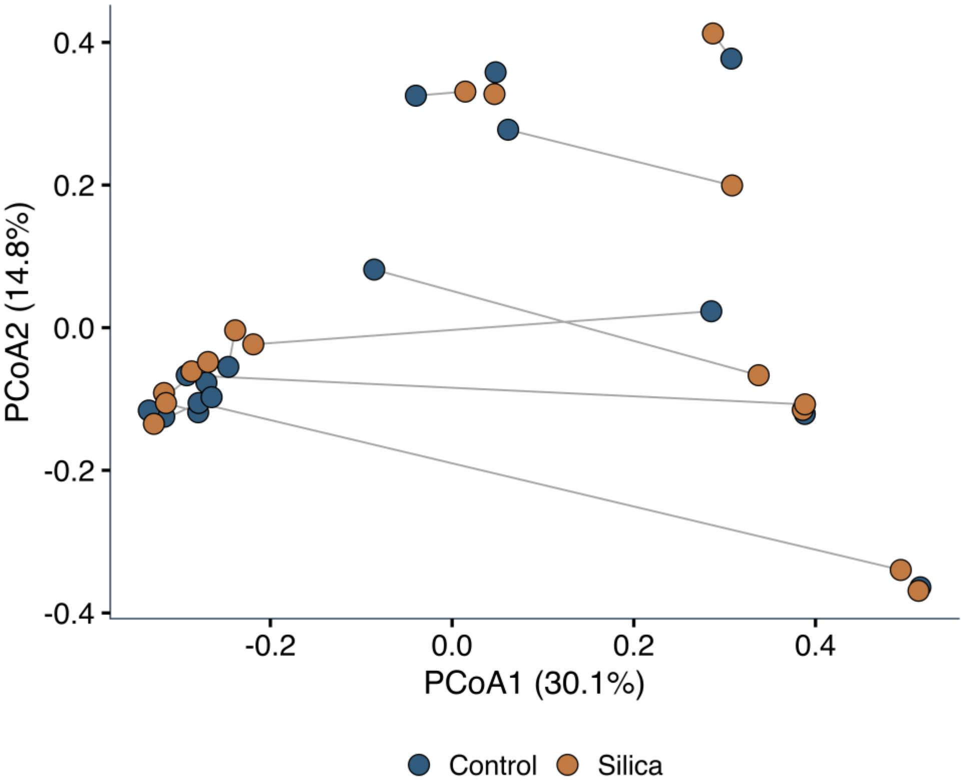


*Supplementary figure 2. PCoA of Bray-Curtis distances of microbiome, with control (blue) and silica (orange) samples. Lines indicate replicates.*

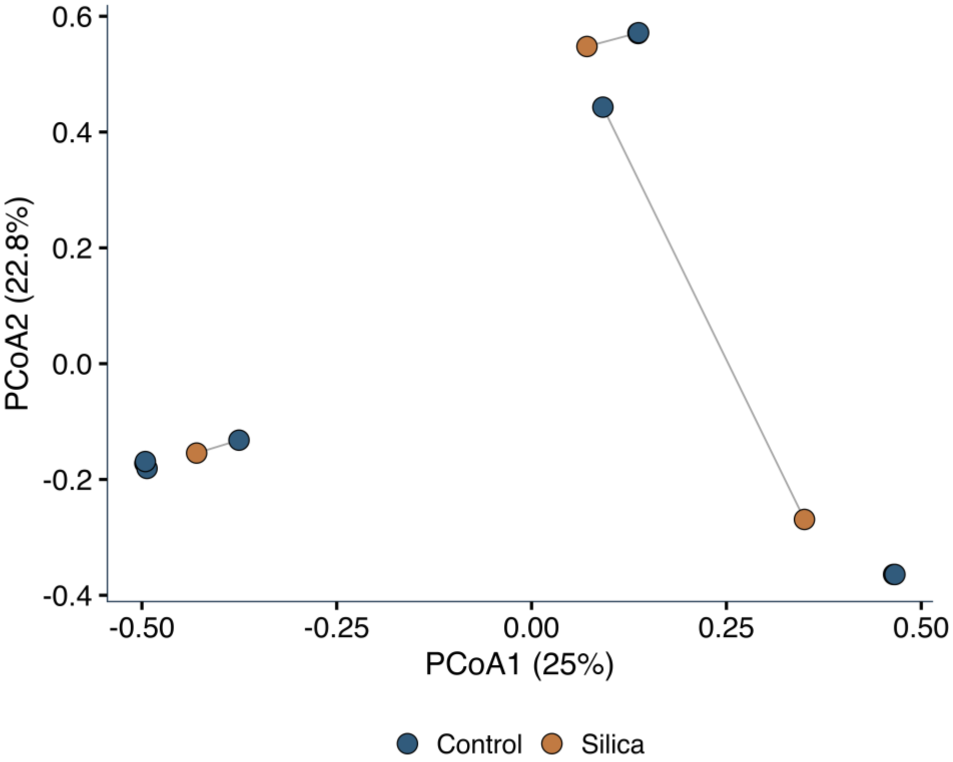


*Supplementary figure 3. PCoA of Bray-Curtis distances of Diet, with control (blue) and silica (orange) samples. Lines indicate replicates.*
